# Marine sulfur auxotrophs have lower sulfur protein demands

**DOI:** 10.64898/2026.12.21.775961

**Authors:** Michelle A. DeMers, Jaclyn K. Saunders, Benjamin J. Tully, Erin L. McParland

**Author notes:** Address correspondence to Erin L. McParland,.

## Abstract

Marine microbes acquire the essential macronutrient sulfur either through assimilatory sulfate reduction (ASR) or by assimilating sulfur from dissolved organic sulfur (DOS). ASR is metabolically costly and many streamlined heterotrophs are sulfur auxotrophs incapable of ASR. The assimilation of sulfur is dependent on both the genomic potential of a taxon as well as the oxidation state (reduced or oxidized) of the DOS molecule’s sulfur functional group. The prevalence of the two sulfur assimilation strategies across the marine microbial community remains to be determined. Here, we queried the distribution of ASR and DOS metabolisms and then calculated the proteomic sulfur demands of thousands of reference and in situ marine prokaryotic genomes. More than 30% of genomes were missing all ASR-related genes, both in the previously identified sulfur auxotroph groups of SAR11 (*Pelagibacteraceae*) and SAR86, as well as six new putative sulfur auxotroph groups, including low-GC *Actinobacteriota*, *Patescibacteria*, and *Firmicutes*. Genes for using the oxidized DOS molecule sulfolactate were statistically associated with sulfur auxotrophy. Auxotrophs cannot assimilate the sulfur group of this molecule, highlighting that DOS molecules are also an important source of carbon for this group. Critically, we found the sulfur content of predicted proteomes was significantly lower in genomes of sulfur auxotrophs as compared to genomes capable of ASR, suggesting that both ecological and evolutionary pressures drive the use of DOS in the ocean. Our genomic survey provides evidence of potential competition for DOS within marine microbial communities when environmental conditions select for the assimilation of sulfur from DOS.

**IMPORTANCE:** Sulfur is an essential nutrient for all life. In the ocean, inorganic sulfate is abundant and therefore, sulfur is assumed to be a non-limiting nutrient for marine microbial communities. However, some of the most abundant marine heterotrophs cannot reduce sulfate and must assimilate sulfur from an already reduced organic sulfur form. In this study, we surveyed the genomic potential, or lack thereof, for assimilatory sulfate reduction across thousands of marine microbial genomes. We found that the genomes of microbes incapable of sulfate reduction exhibit characteristics of streamlined genomes, and they also have inherently lower protein sulfur demands. By mapping diverse organic sulfur metabolisms alongside assimilatory sulfate reduction, we suggest that microbial acquisition of sulfur in the ocean is more complex than previously assumed and the strategies of acquisition vary by heterotrophic lifestyle and evolutionary histories.

## INTRODUCTION

Marine microbial communities in the surface ocean perform critical ecosystem functions that depend on the acquisition of essential nutrients from the local environment (Cavicchioli et al. 2019; Hunter-Cevera et al. 2005). Although sulfur is an essential macronutrient required for all life, its importance for marine microbes is typically overlooked due to the 28 mM concentration of sulfate available throughout the global ocean, which is orders of magnitude greater than traditional limiting nutrients (Moore et al. 2013). Cellular sulfur quotas in marine microbial communities are similar to those of phosphorus, and sulfur is primarily incorporated into proteins as well as sulfolipids, sulfate esters, and other sulfur metabolites (Ho et al. 2003; Moran and Durham 2019). In the oxic ocean, cellular sulfur demands are assumed to be fulfilled via assimilatory sulfate reduction (ASR), which reduces the highly abundant sulfate ion into a reduced form for subsequent assimilation (Fig. 1A). However, ASR is a costly metabolism, requiring eight electrons to reduce sulfate from a +VI oxidation state to the -II oxidation state of sulfide (Moran and Durham 2019). Instead, many marine prokaryotes can directly assimilate reduced sulfur from dissolved organic sulfur (DOS) metabolites which are released as metabolic products by the microbial community and exchanged through the ocean’s labile dissolved organic matter pool (Kiene et al. 2000; Malmstrom et al. 2004; Moran et al. 2022). In fact, some of the most abundant marine heterotrophic bacteria are sulfur auxotrophs lacking the enzymatic machinery for ASR and must acquire all cellular sulfur from DOS metabolites (Tripp et al. 2008; Dupont et al. 2012). The standing stock of labile DOS metabolites, however, is significantly lower than the non-limiting concentrations of inorganic sulfate (Moran et al. 2022; del Valle et al. 2015). Thus, understanding the role of sulfur in marine microbial community metabolisms requires a better understanding of their cellular sulfur demands and their potential to assimilate labile DOS metabolites, both of which are expected to be taxon and molecule specific.

**Figure 1.**
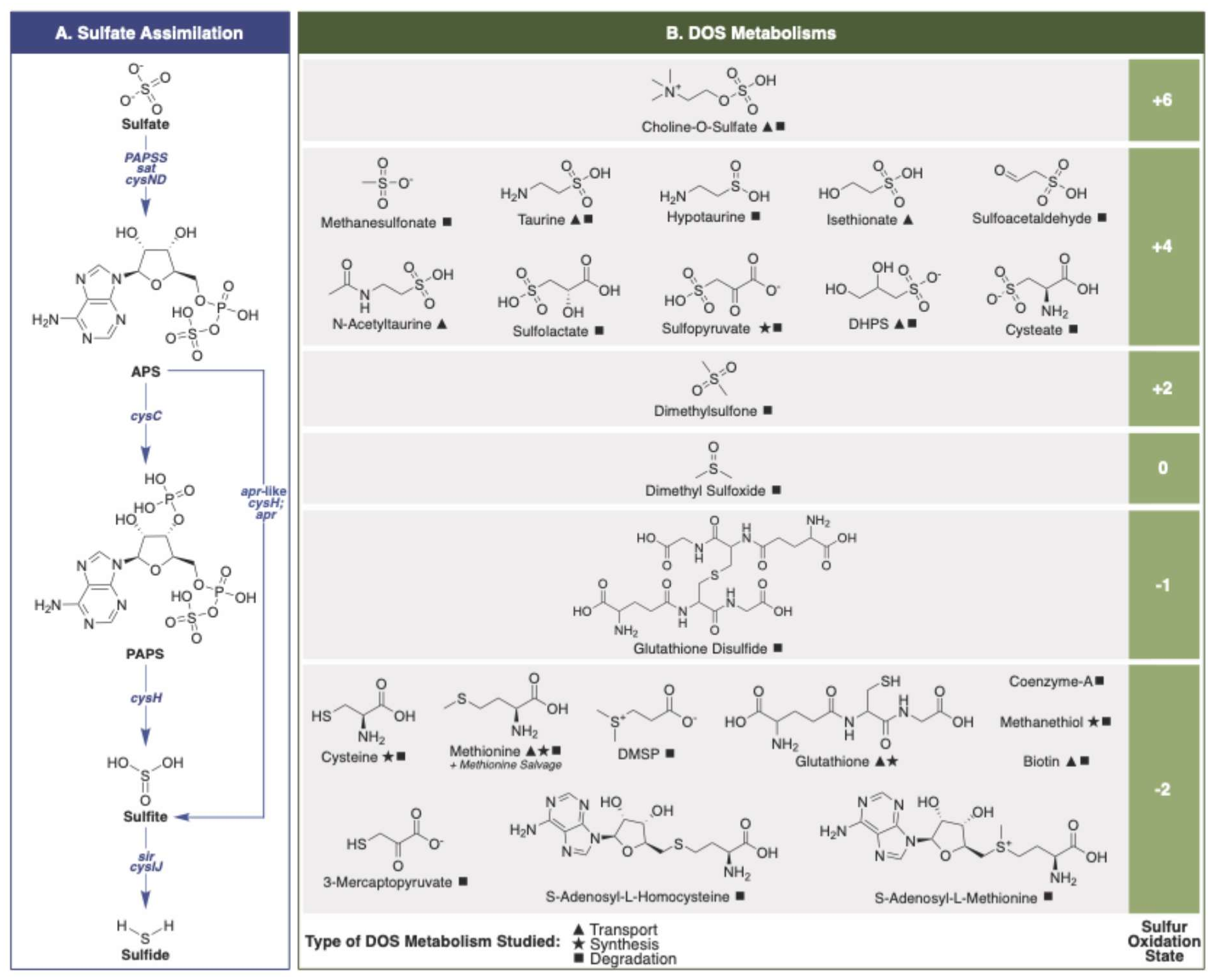
A schematic of the genes and pathways queried for sulfate assimilation and DOS metabolisms. A. Genes utilized to assess the presence of the assimilatory sulfate reduction (ASR) pathway in marine prokaryotes. ASR is completed in a three- or four-step pathway. In the first step, sulfate is activated through adenylation to adenosine 5’ phosphosulfate (APS) by ATP sulfurylase. After adenylation, adenosine 5’ phosphosulfate is either 1) directly reduced to sulfite by APS reductase (encoded by apr or apr-like cysH) or 2) phosphorylated to 3’-phosphoadenosine 5’-phosphosulfate (PAPS) by APS kinase (encoded by cysC) and then reduced to sulfite by PAPS reductase (encoded by cysN). In the last step, sulfite is converted to sulfide by sulfite reductase. The first and last reactions in the pathway have multiple genes that encode for enzymes that are known to perform the respective step. B. DOS metabolites for which the metabolisms of were surveyed in marine prokaryotes. For each compound shown, symbols next to compound name denote the surveyed pathway type (transport, synthesis, or degradation). Sulfur oxidation state in each DOS metabolite is denoted. The genes for sulfate transport, sulfite export, and sulfite oxidation are not shown, but were also surveyed. DHPS, 2,3-dihydroxypropane-1-sulfonate; DMSP, dimethylsulfoniopropionate.

Many key taxonomic groups of heterotrophic microbial communities have distinct strategies for sulfur acquisition and assimilation. Previous work established two key taxonomic groups as sulfur auxotrophs missing the ASR machinery: *Pelagibacteraceae* (SAR11 clade), which can grow on the DOS metabolites methionine or dimethylsulfoniopropionate (DMSP), and the SAR86 clade, which is uncultivated (Tripp et al. 2008; Dupont et al. 2012; Henson et al. 2018). The uncultivated Marine Group IIa Archaea (*Poseidoniaceae* family) have also been hypothesized to be sulfur auxotrophs as the enzymes for the first steps of ASR are absent in their genomes (Orellana et al. 2019). Microbes with complete ASR pathways, or sulfate assimilators, are assumed to assimilate sulfur from inorganic sulfate, but have also been shown to assimilate sulfur from DOS metabolites. For example, the Alphaproteobacterium *Ruegeria pomeroyi* assimilates 100% of its sulfur demand from DMSP when presented the option (Wirth et al. 2020), and *Prochlorococcus* and *Pelagibacteraceae* compete for methionine and DMSP in co-culture (Becker et al. 2019). The absolute prevalence and the environmental drivers of DOS assimilation across the entire microbial community remain to be determined, but it is possible that competition for DOS metabolites between sulfur auxotrophs and sulfate assimilators is more widespread than currently recognized.

The assimilation of sulfur from DOS metabolites also depends on the molecules’ structure and corresponding sulfur functional group (Fig 1B). Although our understanding of DOS metabolites’ utilization by marine microbial communities was previously limited to a few known metabolites like methionine and DMSP, knowledge of DOS metabolites has expanded in the last decade through pathway-analyses and direct detection (e.g. Spielmeyer et al. 2011; Durham et al. 2019; Landa et al. 2019; Ma et al. 2025). For example, 5’-methylthioadenosine (MTA), a DOS metabolite that contains a reduced sulfur functional group, has been commonly reported in recent ocean metabolomes (Fiore et al. 2015; Liu et al. 2022; Sacks et al. 2022; Johnson et al. 2023; Bayer et al. 2024), but its role in the microbial loop remains elusive. Sulfonates (e.g. 2,3-dihydroxypropane-1-sulfonate (DHPS)) are a recently recognized class of important DOS metabolites (Durham et al. 2019) that contain an oxidized sulfur functional group. The oxidation state of the DOS metabolite’s sulfur functional group will determine the availability and fate of sulfur in DOS. Sulfur auxotrophs can only assimilate sulfur from DOS metabolites that contain an already reduced sulfur functional group, like those of methionine, DMSP, and potentially MTA. In contrast, the sulfur functional group of oxidized DOS metabolites, like the sulfonates, is not available to sulfur auxotrophs, and these molecules are more likely to be used as carbon or energy sources after which the oxidized sulfur group is simply exported (Wienhausen et al. 2022; Durham et al. 2015).

Herein, we provide genomic evidence of the potential competition for DOS in global ocean microbial communities by annotating the presence and absence of ASR and different DOS metabolisms using a recent compilation of marine prokaryotic genomes comprised of complete reference genomes, metagenome-assembled genomes, and single-cell amplified genomes (Paoli et al. 2022). We also correlated the potential for ASR with the calculated sulfur content of the genomes’ predicted proteomes. Finally, we used indicator species analysis to identify DOS metabolisms that are indicative of sulfur auxotrophy or sulfate assimilation.

## MATERIALS AND METHODS

### Genomes

We obtained amino acid FASTA files of genomes and corresponding metadata from the Ocean Microbiomics Database (OMD) v1.1 (Paoli et al. 2022). We retained genomes with assigned GTDB taxonomy and ≥ 75% completeness (OMD’s “Mean Completeness” is the average of Anvio and CheckM estimates), yielding 15,969 genomes. We also utilized OMD metadata for %GC content, genome size, and coding density. Genomes were grouped at least to the domain and phylum levels provided in OMD, and phyla with large numbers of taxa (e.g. *Proteobacteria*, *Cyanobacteria*) were further divided into class, family, or genus (Fig. 2B). When applicable, we also defined biogeochemically-relevant groups at other taxonomic levels: *Pelagibacteraceae*, SAR86, SAR92, Marine Group IIa Archaea (*Poseidoniaceae* family), Marine Group IIb Archaea (*Thalassoarchaeaceae* family), and low- and high-%GC *Actinobacteriota* and *Rhodobacteraceae*. We defined low- and high-%GC *Actinobacteriota* and *Rhodobacteraceae* as genomes with reported %GC contents of ≤ 40%) and >40%, respectively.

**Figure 2.**
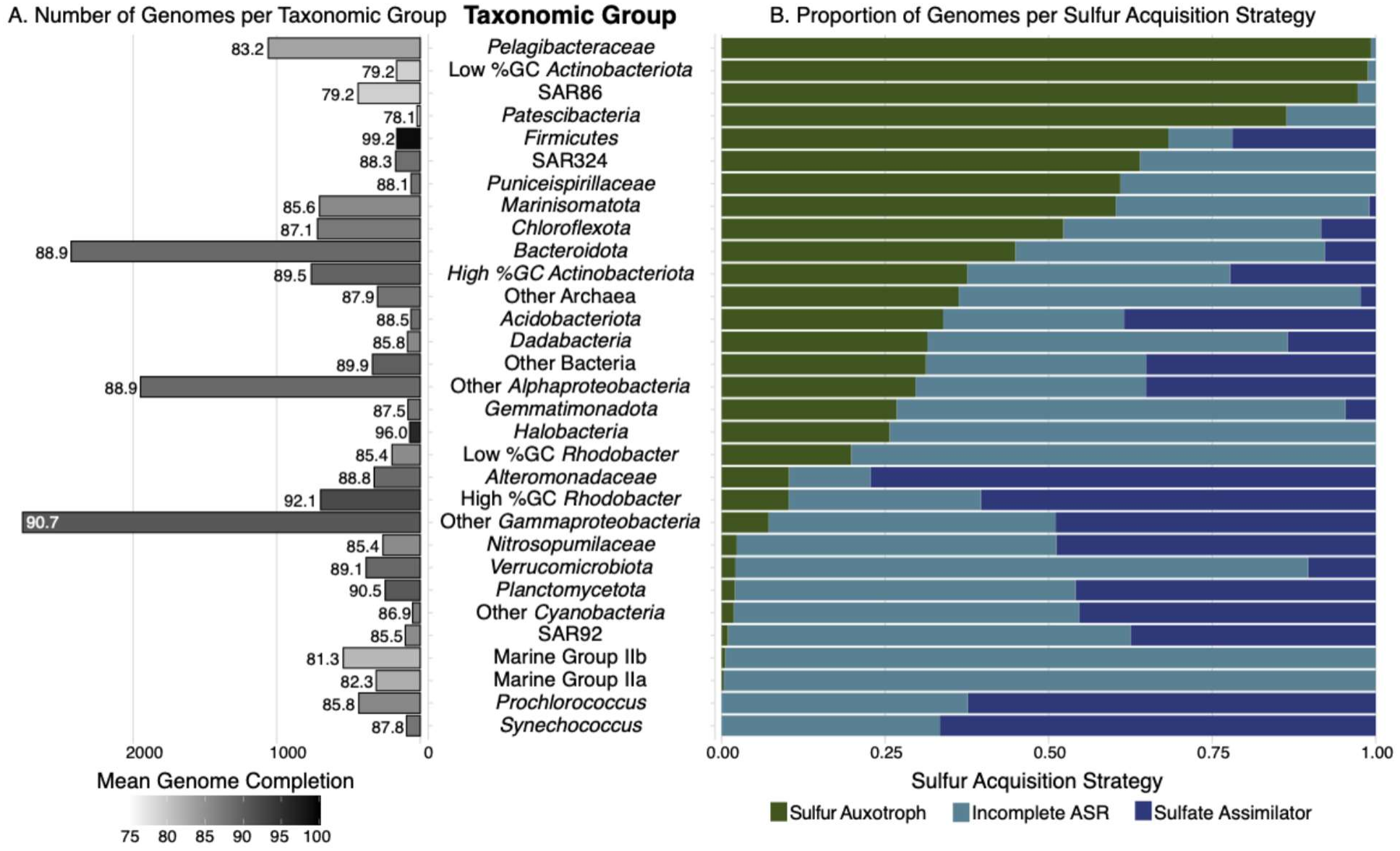
(A) The number of genomes in each taxonomic group. The shading and annotation next to the bars represent mean genome completeness of each group. (B) The relative abundance of genomes of each taxonomic group classified by assimilatory sulfate reduction (ASR) pathway completeness as putative sulfur auxotrophs (green), genomes with incomplete ASR (cyan), or sulfate assimilators (blue).

### Assimilatory sulfate reduction (ASR) pathway analysis

We constructed ASR pathways using the Kyoto Encyclopedia of Genes and Genomes (KEGG) (Kanehisa et al. 2025) and MetaCyc (Caspi et al. 2014) (Fig. 1A). All ASR genes of interest had KEGG Orthologies (KO) identifiers (Table S1) and pathway logic was defined based on known steps required for a given pathway (Table S2). KOs were searched in all genomes using KofamScan from KofamKOALA (Aramaki et al. 2020). We manually adjusted the KofamKOALA pre-computed score thresholds using the known sulfur auxotrophs of *Pelagibacteraceae* as a reference. If any *Pelagibacteraceae* genome scored above the precomputed score threshold for a sulfate assimilation KO, we raised the threshold to the highest score obtained by the group. If all *Pelagibacteraceae* genomes scored below the pre-computed score, we lowered the threshold to the highest *Pelagibacteraceae* score.

CysH homologs can function as either PAPS reductases or APS reductases (Bick et al. 2000). To distinguish between these functions, we built a phylogenetic tree of all *cysH* (K00390) sequences identified with KofamScan and included reference sequences previously shown to reduce PAPS (true *cysH*) or APS (*apr*-like *cysH*) (Bick et al. 2000). *CysH* sequences were aligned with Clustal Omega v1.2.4 (Sievers et al. 2011) and the tree was built with FastTree v2.1.8 using the WAG+CAT model (‘-wag‘ option; Price et al. 2010). We inferred that genomes use *cysH* as a PAPS reductase when found in the true *cysH* clade and as an APS reductase when found in the *apr*-like *cysH* clade.

### Sulfur protein contents

Predicted amino acid sequences were filtered to retain only those sequences > 100 and <= 2,000 residues long (Nevers et al. 2023). For each protein, we calculated the frequencies of methionine, cysteine, and the total sulfur content (methionine plus cysteine) as a ratio of protein length, and then averaged these frequencies across all proteins in each predicted proteome as follows:

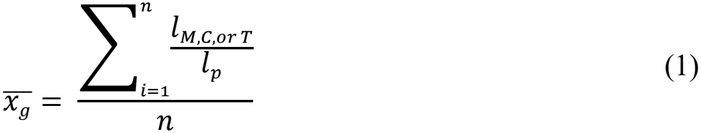

where 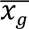 is the mean sulfur content of the predicted proteome of genome *g*, *l_M,C,or T_* is the number of methionine (M), cysteine (C), or both (T) in predicted protein *p*, *l*_p_ is the number of amino acids in predicted protein *p*, and *n* is the total number of predicted proteins in genome *g*.

Following Bragg et al. (2006), we modeled the average proteome sulfur content as a function of %GC content. Under this null model, proteome sulfur content is highest when genomic %GC content is equivalent to the average %GC content of the methionine (AUG, %GC = 33%) and cysteine (UGU, %GC = 33%; UGC, %GC = 67%) codons, which equates to an average %GC content of 44%. We compared our observations to this null model by fitting a quadratic least-squares regression to the calculated sulfur content of predicted proteomes and the reported %GC content of genomes (proteomic sulfur content ∼ %GC + %GC²) using the lm function in R.

### DOS metabolism pathway analysis

We curated a custom database of genes required for the catabolism, synthesis, and transport of key DOS metabolites (Tables S1 and S2) and used it to determine the presence or absence of a total of 37 pathways in each genome. These comprised 22 degradation pathways, in which the DOS metabolite is the reactant; 10 transport pathways for any known transporters of DOS metabolites; and 5 synthesis pathways, in which the DOS metabolite is the product.

Most pathways were compiled from KEGG (Kanehisa et al. 2025) and MetaCyc (Caspi et al. 2014) using KOs found in the reference pathways for Sulfur metabolism (map00920), Cysteine and methionine metabolism (map00270), Taurine and hypotaurine metabolism (map00430), and Glutathione metabolism (map00480). For DOS metabolisms lacking KOs, we used HMM profiles previously compiled by Landa et al. (2019), and we built custom HMM profiles using gene sequences from North et al. (2017) to survey alternative methionine salvage pathways. These custom HMM profiles were built by searching for the genes from North et al. (2017) using BLASTp (e-value ≤ 1e^-15^ and percent coverage ≥ 75%) in reference genomes of prokaryotic isolates downloaded from the Integrated Microbial Genomes Joint Genome Institute as in Paerl et al. (2018), aligning sequences with MAFFT v7.487 (Katoh et al. 2002; Katoh and Standley 2013), and making the HMM profile from the alignment with HMMER 3.3.2 (Eddy 2011). The score cutoff for each custom HMM profile was set at the third quartile of the resulting scores. Any pathways added to supplement those available in KEGG are defined in Table S1.

We considered an enzymatic step present if at least one subunit of its enzyme was detected. Most degradation and synthesis pathways (20 of 27) consist of a single step. For multistep degradation and synthesis pathways, we calculated a completion value and used a presence threshold based on pathway length and metabolite position in the pathway (Tables S1 and S2). Specifically, the three- to six-step pathways of methionine synthesis required a completion value of greater than 0.66, and the three-step pathway of choline-O-sulfate degradation was present if a genome contained the first step of the pathway, which hydrolyzes choline-O-sulfate. Lastly, step two of methionine degradation (DNA methyltransferase) was disregarded as a required step due to widespread absence across the dataset.

### Statistical analyses and presentation

All statistical tests were performed in R (v4.4.1). We used a two-sided Wilcoxon rank-sum test with Benjamini–Hochberg correction to compare traits between genome groups with different sulfur acquisition strategies. To identify pathways indicative of certain groups (sulfate assimilators or sulfur auxotrophs), we conducted an indicator species analysis (ISA) using the *multipatt* function from the *indicspecies* package v1.8.0 (De Cáceres and Legendre 2009). Indicator species analysis was calculated with a presence and absence transformed matrix as follows:

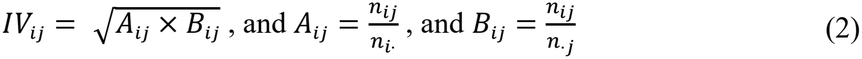

where *IV_ij_* is the indicator value of metabolism *i* in group j, *n_ij_* is the number of genomes in group *j* (sulfur auxotroph or sulfate assimilator) that harbor DOS metabolism *i*, *n_i_*_⋅_ is the number of genomes that contain metabolism *i*, and *n*_⋅_*_j_* = the number of genomes in group *j*.

We built a phylogenetic tree using any available 16S rRNA gene sequence for the OMD genomes (n = 4,457 genomes had complete 16S rRNA gene sequences). These sequences were aligned with Clustal Omega v1.2.4 (Sievers et al. 2011) and a tree was built with FastTree v2.1.8 (Price et al. 2010) using the GTR+CAT model for nucleotide sequences (options ‘-gtr-’ and ‘-nt’). We manually rooted at the archaeal clade. We also built a condensed, representative tree using a subset of genomes (n = 48). Sequences were aligned with Clustal Omega and the final tree was built with RaxML v8.2.9 (Stamatakis 2014) under the GTRGAMMAI model (-m GTRGAMMAI). We used rapid bootstrapping with a search for the best-scoring maximum-likelihood tree (-f a), with the number of bootstrap replicates determined by the autoMRE criterion (-N autoMRE), and random seeds of 354 for bootstrapping (-x) and 821 for parsimony inference (-p). We rooted the tree using the auxotrophic representation of “other archaea” (genome ID MARD_SAMD00000482_REFG_MMP00000482) as the outgroup (‘-o‘’option).

## RESULTS

Of the genomes (n = 15969) included in this survey, 77% are metagenome-assembled genomes (MAGs), 12% are single-cell amplified genomes (SAGs), and 11% are reference genomes. These genomes were grouped into 31 different taxonomic groups and have an average mean completeness of 88% (range 75 - 100%) and average mean contamination of 1.4% (range 0 - 22%) (Fig. 2A).

### Assimilatory Sulfate Reduction

We first queried the genomes for all KOs involved in ASR (Fig. 1A). As expected, none of the genomes contained the reductase gene *APR* (K05907) used by plants and algae. However, bacterial *cysH*, typically annotated as a PAPS reductase, can also function as an APS reductase (*apr*-like cysH), depending on its sequence (Bick et al. 2000). The *cysH* genes detected here formed two distinct clades (Fig. S1), and, as previously observed (Bick et al. 2000), sequences in the *apr*-like *cysH* clade contained four distinct cysteine motifs, each present in >99.5% of sequences in the clade (Fig. S2). Thus, marine prokaryotes encode both the three-step and four-step ASR pathways (Fig. 1). Across all genomes, 25% (n = 4004) contained all KOs required for one of the ASR subpathways, 41% (n = 6626) contained at least one of the required KOs, and 33% (n = 5339) were missing all of the required KOs. Hereafter we refer to genomes with a complete ASR pathway as sulfate assimilators, genomes with some but not all required KOs as genomes with incomplete sulfate assimilation, and genomes with none of the required KOs as putative sulfur auxotrophs.

Taxonomic groups dominated by sulfate assimilators included *Alteromonadaceae* (77% of genomes in the taxonomic group), *Synechococcus* (67%), *Prochlorococcus* (62%), and high %GC *Rhodobacteraceae* (60%) (Fig. 2B). Most sulfate assimilator genomes (71%) contained the *apr*-like *cysH,* making the three-step ASR pathway most common. In addition, 58% of the sulfate assimilator genomes encoding the *apr*-like *cysH* also contained a copy of *cysC* or *cysNC*, the APS kinase (K00860 or K00955). The remaining sulfate assimilator genomes (29%), which were primarily *Gammaproteobacteria* or *Cyanobacteria,* encoded both *cysC* and *cysH* to complete the four-step ASR pathway.

Taxonomic groups dominated by genomes with incomplete ASR included the Marine Group IIa Archaea (99% of genomes in the taxonomic group), Marine Group IIb Archaea (99%), *Verrucomicrobiota* (88%), low %GC *Rhodobacteraceae* (80%), *Halobacteria* (74%), *Gemmatimonadota* (69%), SAR92 (62%), *Dadabacteria* (55%), and *Planctomycetota* (52%). The high frequency of incomplete ASR likely reflects, in part, our stringent criteria for requiring all steps to be considered a complete ASR pathway, whereas previous work often uses only the first step of ASR as an indicator of the pathway’s presence (Payette 2025).

Taxonomic groups dominated by an absence of all ASR genes included a majority of *Pelagibacteraceae* (99% of genomes in the taxonomic group) and *SAR86* (97%), consistent with previous observations (Tripp et al. 2008; Dupont et al. 2012). Other key taxonomic groups dominated by putative sulfur auxotrophs included low %GC *Actinobacteriota* (99%), *Patescibacteria* (86%), *Firmicutes* (68%), *SAR324* (64%), *Puniceispirillaceae* (61%), and *Marinisomatota* (60%). The putative sulfur auxotroph genomes also exhibited characteristics of genome streamlining. As compared to all sulfate assimilator genomes, the putative sulfur auxotroph genomes had a significantly lower %GC content, lower genome size, and higher coding density (Wilcoxon rank-sum test, p-value ≤ 0.01). Within each major taxonomic group, genome completeness did not differ significantly between genomes assigned as putative sulfur auxotrophs versus those assigned as sulfate assimilators with incomplete ASR (Wilcoxon rank-sum test, *P* > 0.01), suggesting that genome completeness was not the driver of auxotroph assignments. The one exception to this significance test was in the *Firmicutes*, which had the highest mean genome completeness of any taxonomic groups. In this group however, putative sulfur auxotroph genomes exhibited significantly higher completeness than other *Firmicutes* genomes, and all but one of these putative sulfur auxotroph genomes were reference genomes.

### Sulfur protein demand

The mean sulfur content of the predicted proteome across all genomes ranged from 2.0 to 4.6%. The average mean sulfur content is 3.51 ± 0.36%. The mean cysteine content (1.02 ± 0.15%) was less than methionine (2.49 ± 0.30%). Proteome sulfur content varied within and across taxonomic groups (Fig. S3). Overall, the Marine Group IIa Archaea, Marine Group IIb Archaea, and the alphaproteobacterial family *Puniceispirillaceae* had the highest mean sulfur contents of > 4%, and only the *Halobacteria* (Archaea) and low %GC *Actinobacteriota* had mean sulfur contents of < 3%. The contribution of cysteine to the mean sulfur content was always ≤ 45% (Fig. S4). All taxonomic groups’ cysteine content ranged from 25 to 30%, with two exceptions: cysteine’s contribution was markedly higher in all *Cyanobacteria* (>35%) and was markedly lower in the *Firmicutes* (21%). Most notably, the mean sulfur content of the predicted proteomes of putative sulfur auxotrophs (3.32 ± 0.30%) was significantly less than that of the genomes with incomplete ASR pathways (3.61 ± 0.38%) and the assimilator genomes (3.61 ± 0.31%) (Wilcoxon rank-sum test p-value ≤ 0.01, Fig. 3A). This difference between putative sulfur auxotrophs and the other groups remained significant after excluding *Pelagibacteraceae,* the largest group of sulfur auxotrophs (Fig. S5), and when only reference genomes were included in the significance test (Fig. S6).

**Figure 3.**
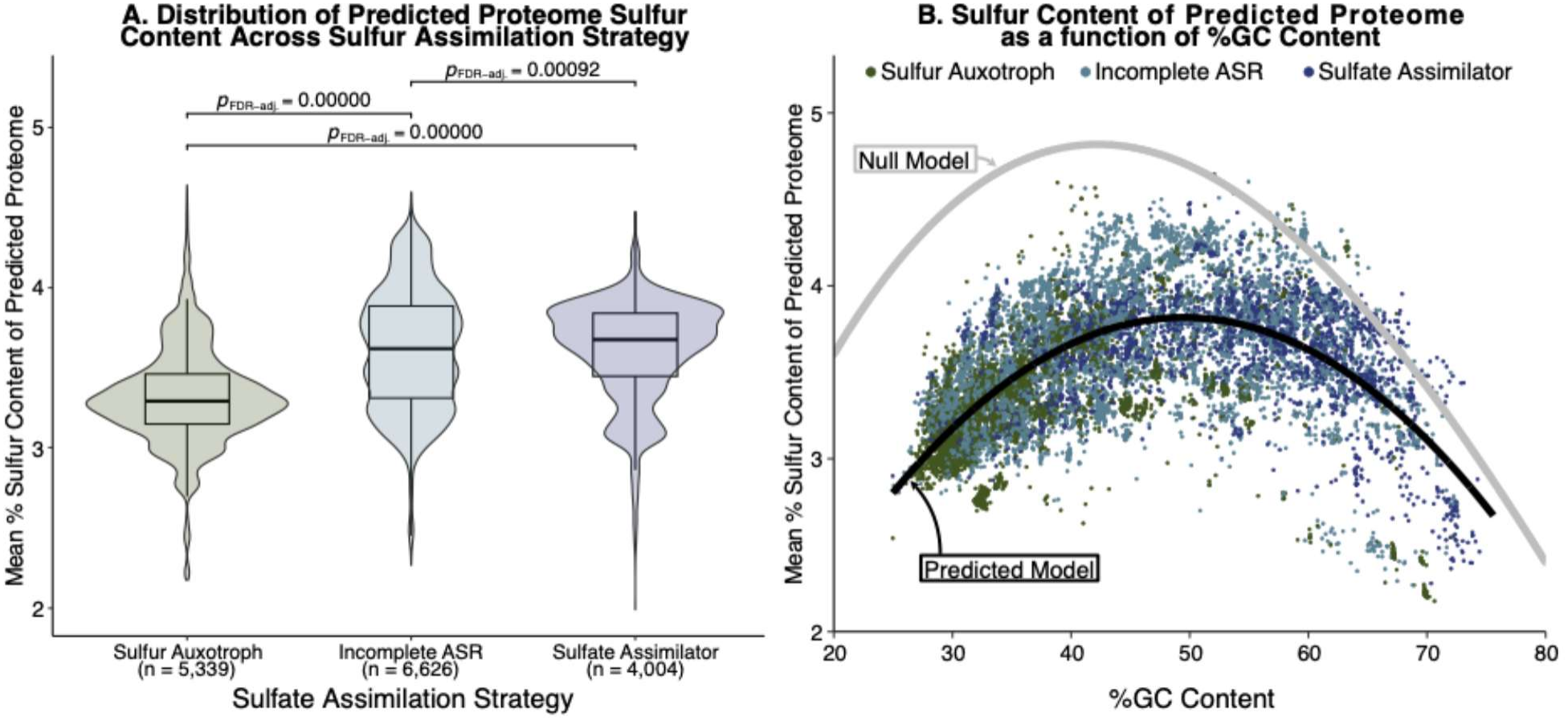
(A) The mean percent sulfur content of predicted proteomes for genomes classified by assimilatory sulfate reduction (ASR) pathway completeness as putative sulfur auxotrophs (green), genomes with incomplete ASR (cyan), or sulfate assimilators (blue). The violin plots depict probability distributions of all genomes in each group. (B) The mean percent sulfur content of predicted proteomes plotted as a function of the respective genome’s %GC content. The grey line reflects the null sulfur proteome content predicted by codon frequencies. The black line represents the quadratic least-squares fit of the observed sulfur proteome contents.

Under a null model based on codon composition alone, proteome sulfur content should peak at intermediate %GC content. This is due to the average 44% %GC content of the methionine (AUG, 33% GC) and cysteine (UGU, 33%; UGC, 67%). Genomes with a %GC content higher or lower than 44% should therefore encode fewer of these codons. Consistent with this expectation, sulfur content of the genomes’ predicted proteomes exhibited a concave parabolic relationship with %GC content (quadratic least-squares regression, *R*² = 0.40; Fig. 3B). The observed sulfur content in the predicted proteomes was lower than expected based on the null model of codon frequencies. This difference reflected an observed cysteine content that is lower than expected and a methionine content that is higher than expected based on the null model of codon frequencies (Fig. S7).

To determine if the lower mean sulfur content of putative sulfur auxotrophs’ predicted proteomes is the result of selective adaptation in response to the environment or simply a function of %GC content would require a comparison of low %GC content sulfur auxotrophs and sulfate assimilators. However, this comparison is inhibited by the inherent divide of sulfur auxotrophs’ and sulfate assimilators’ %GC content at the apex of mean sulfur content. Of the total sulfur auxotroph and sulfate assimilator genomes found below this apex, 71% were sulfur auxotrophs, and vice versa, of the total above this apex, 84% were sulfate assimilators.

### DOS synthesis, degradation, transport, and cycling

To determine whether certain DOS metabolisms are differentially associated with sulfate assimilators and sulfur auxotrophs, we surveyed the genomes for pathways that utilize marine DOS metabolites. We selected these metabolites based on their roles in core metabolic pathways as well as previous studies that identified important DOS pathways in the ocean through pathway annotation, transcriptomics, or direct detection with metabolomics *in situ* (Landa et al. 2019; Moran and Durham 2019; Durham et al. 2019; Johnson et al. 2023). While we were querying for the potential uptake and assimilation of DOS metabolites, we also included some synthesis pathways that represent the fate of assimilated sulfate. We then used indicator species analysis (ISA) to identify pathways indicative of sulfur auxotrophy and sulfate assimilation (Fig. 4).

**Figure 4.**
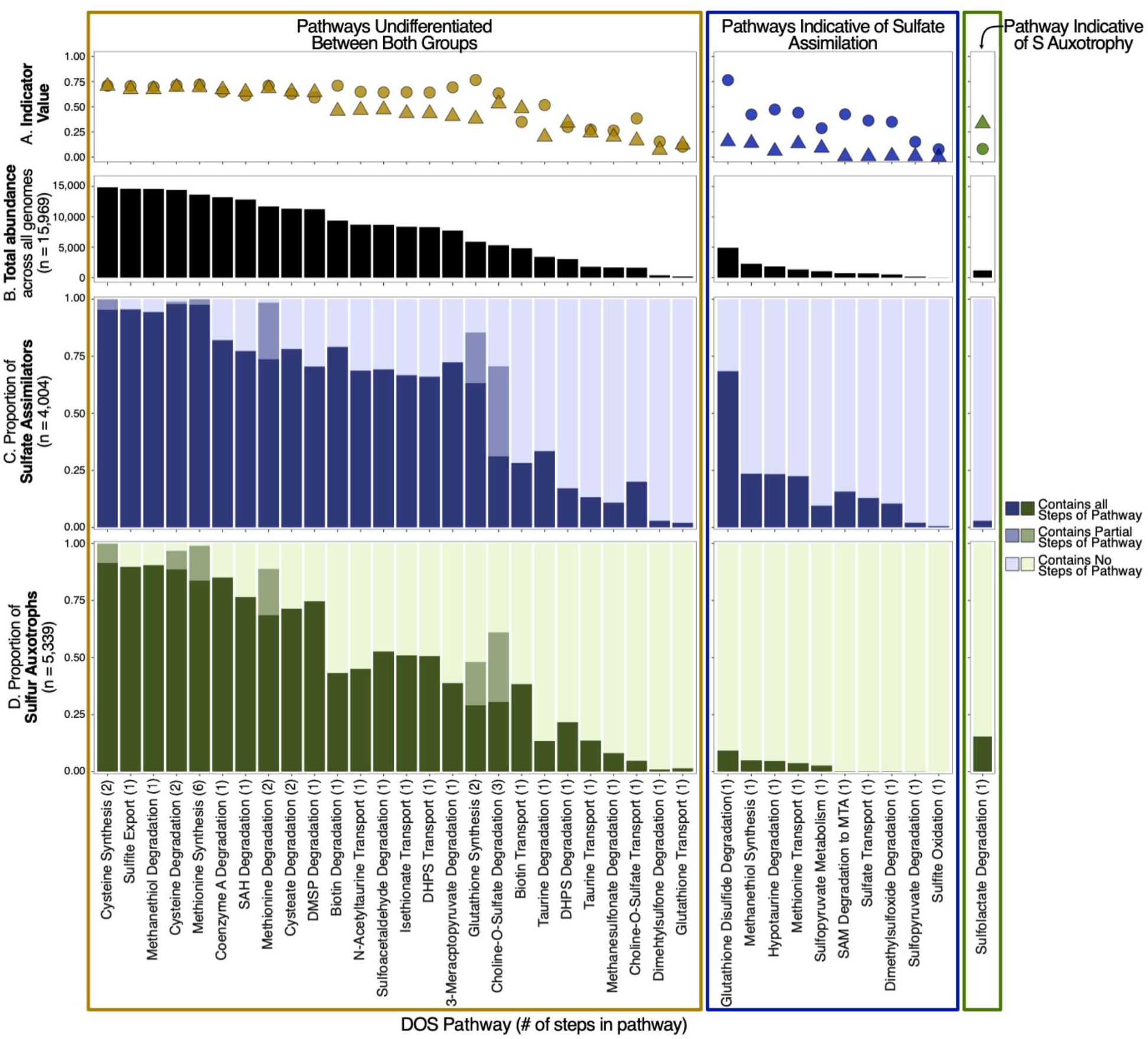
DOS metabolisms and Indicator Species Analysis (ISA) in surveyed genomes. Values in parentheses indicate the number of steps required for completion of the corresponding pathway. The vertical panels group DOS pathways as in the ISA analysis as undifferentiated (yellow), indicator of sulfur auxotrophy (green), and indicator of sulfate assimilators (blue). (A) Indicator scores of the sulfate assimilator (circle) and sulfur auxotroph (triangle) groups for each pathway. (B) Total number of complete DOS pathways across the entire genome dataset. If a pathway has more than one step and not all steps were present in a genome, it was considered absent in this panel. (C) The relative abundance of DOS pathways in genomes of the sulfate assimilator group (blue shades). (D) The relative abundance of DOS pathways in the sulfur auxotroph group (green shades). The color shades in (C) and (D) reflect whether genomes contain all (darkest shade), some (medium shade), or none (lightest shade) of the steps in multi-step pathways. SAH, S-adenosyl-L-homocysteine; DMSP, dimethylsulfoniopropionate; DHPS, 2,3-dihydroxypropane-1-sulfonate; SAM; S-adenosyl-L-methionine; MTA, 5’-methylthioadenosine.

ISA was restricted to genomes with > 85% completeness and < 10% contamination and with either a complete or absent ASR pathway (n = 5711; n = 2461 sulfur auxotrophs and n = 3250 sulfate assimilators). We applied this filter to reduce spurious results from incomplete or contaminated genomes. Indicator values range from 0 to 1 and are calculated as the square root of the product of a specificity and fidelity score (Fig. S8, Table S3). Specificity approaches 1 as a pathway becomes restricted to one group. Fidelity approaches 1 as a pathway becomes present in all genomes in that group. For example, the indicator score of S-adenosyl-L-homocysteine (SAH) degradation for auxotrophs is 0.65. This score reflects a specificity of 0.51 (51% of genomes encoding SAH degradation were auxotrophs) and a fidelity of 0.81 (81% of auxotroph genomes encoded SAH degradation) (Table S4). We allowed the ISA to consider the combination of the two groups—sulfur auxotrophy and sulfate assimilation—as a separate group, meaning that the presence of a pathway is statistically undifferentiated across the two genome groups (Fig. 4).

All 37 DOS pathways surveyed were present in at least 0.2% of the genomes, ranging from the most abundant pathway of cysteine synthesis to the least abundant pathway of sulfite oxidation (Fig. 4). ISA identified 10 pathways as indicative of sulfate assimilators and 1 pathway as indicative of sulfur auxotrophy (adjusted p-values < 0.01) (Table S5). The remaining 26 pathways were not significantly differentiated between the two groups (Fig. 4A). In the following sections, we describe the taxonomic distribution of these pathways across the entire dataset (n = 15969) (Fig. 5).

**Figure 5.**
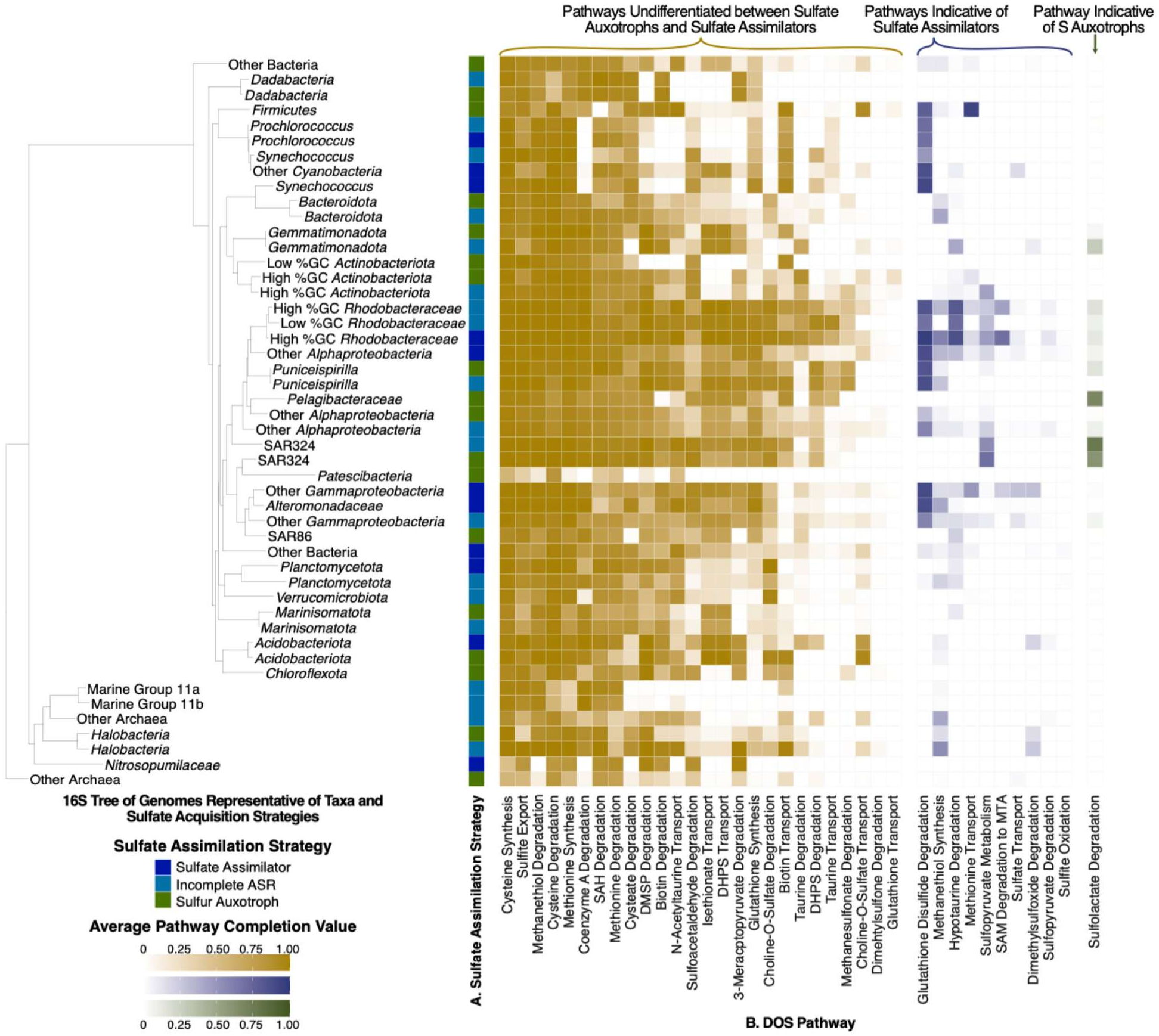
(A). 16S phylogenetic tree of representative genomes from each taxa and sulfate assimilation strategy (sulfate assimilator, incomplete ASR pathway, or sulfur auxotroph). For each major taxonomic group for which >25% genomes comprised one of the three strategies, we randomly selected one representative genome; some taxa are therefore represented by more than one genome. (B). The shading of each box reflects the average percent completion of each DOS pathway (n = 36) in all genomes of the taxonomic group and respective strategy. The color scale reflects the DOS pathways’ indicator group of undifferentiated (yellow), sulfur auxotroph (green), or sulfate assimilator (blue) as identified by indicator species analysis. The DOS pathways are further sorted by their relative abundance across the dataset, as in Fig. 4. Genomes not represented in this tree include those from taxa that did not have a full 16S sequence and those for which a sulfur acquisition strategy comprised a minor contribution to the group (i.e. <25% of a taxonomic group) in a given taxonomic group (Table S6). SAH, S-adenosyl-L-homocysteine; DMSP, dimethylsulfoniopropionate; DHPS, 2,3-dihydroxypropane-1-sulfonate; SAM; S-adenosyl-L-methionine; MTA, 5’-methylthioadenosine.

Of the 26 undifferentiated pathways, 9 were widespread in both groups, with high indicator values (≥0.5) for the combined group driven mainly by high fidelity (Tables S3 and S4). These pathways include Cysteine Synthesis, Sulfite Export, Methanethiol Degradation, Cysteine Degradation, Methionine Synthesis, Coenzyme A Degradation, SAH Degradation, Methionine Degradation, and Cysteate Degradation, which were each present in more than 70% of all genomes in the dataset (Fig. 4B). The remaining 17 undifferentiated pathways had at least one group with low indicator values (indicator values ≤ 0.5), indicating that they were uncommon in both sulfate assimilators and sulfur auxotrophs (Fig. 4A).

Among the pathways indicative of sulfate assimilation, glutathione disulfide degradation had the highest indicator value (0.76) (Fig. 4). This pathway was present in 68% of all sulfate assimilator genomes, including 91% of sulfate assimilating *Alphaproteobacteria*, 89% of sulfate assimilating *Gammaproteobacteria*, and 74% of sulfate assimilating *Cyanobacteria* (Fig. 5, Fig. S9). The only pathway identified as an indicator of sulfur auxotrophy was sulfolactate degradation (Fig. 4). The distribution of this pathway across the sulfur auxotrophs exhibits high taxonomic specificity, where 87% of the sulfur auxotroph genomes capable of sulfolactate degradation were *Pelagibacteraceae* (Fig. 5, Fig. S9).

### Methionine salvage in marine microbes

In addition to previously surveyed DOS metabolisms, we also investigated metabolisms related to the utilization of 5’-methylthioadenosine (MTA) alongside related pathways for methionine salvage (MSP) and methylation processes (Fig. S10). MTA cellular concentrations and related by-products are regulated either by both the multi-substrate enzyme *mtnN,* which also acts on S-adenosyl-L-homocysteine, and the enzyme *mtnK* or only the MTA phosphorylase *mtnP*. Genomes that contain the single substrate enzyme *mtnP* therefore also require the S-adenosyl-L-homocysteine hydrolase *ahcY*. More than half of all surveyed genomes contained MTA phosphorylase (64%), and a majority of surveyed genomes contained the *ahcY* gene (80%). Fewer genomes contained *mtnN* (22%), mtnK (18%), or both genes for this two-step pathway (5%). The product of MTA degradation, S-Methyl-5-thio-D-ribose 1-phosphate (MTRP), is converted to 5’-methylthioribulose-1-phosphate (MTRuP) by the isomerase *mtnA*, which 29% of all surveyed genomes contained.

Only 0.4% and 5% of all genomes surveyed contained all or at least one, respectively, of the genes required to complete the second half of the canonical MSP, which regenerates methionine from MTRuP through condensation, dephosphorylation and amination (Fig. S10). We also queried our genomes for potential alternatives to complete the second half of the MSP as presented in (North et al. 2017, 2016; Erb et al. 2012; Nakano et al. 2013) (Fig. S10). Anaerobic ethylene-forming MSP was the most common alternative MSP in our genomes. While 25% of all surveyed genomes were capable of the first step of this pathway which cleaves MTRuP to 2-methylthioacetaldehyde via *ald2*, the remaining genes in the shunt remain unidentified and therefore it is unknown if this pathway is truly being employed for MSP (North et al. 2017).

## DISCUSSION

### Sulfur acquisition strategy is distinct across marine microbial lineages

The ocean microbiome utilizes different strategies to acquire the macronutrient sulfur, but the prevalence of these strategies has not been previously assessed. ASR is assumed to be the primary mechanism used by non-sulfur auxotrophs to satisfy cellular sulfur demands due to the abundance of sulfate in the ocean (Cuhel et al. 1982). ATP sulfurylase, encoded by *PAPSS*, *sat*, or *cysND*, performs the first step of ASR and is often used as a diagnostic for the presence of the pathway (Payette 2025; Kopriva et al. 2008). Here, we used a more stringent criteria by requiring a complete ASR pathway to assign genomes the potential to perform ASR. Additionally, querying the entire ASR pathway allowed us to distinguish between genomes containing the three- or four-step ASR pathways, which diverge at the second step (Fig 1A).

The three-step pathway of ASR is the canonical pathway used by plants and eukaryotic algae which utilize the *APR* gene, while the four-step pathway via PAPS is the canonical pathway used by bacteria, including *Escherichia coli* (Leyh et al. 1988, Kopriva et al. 2008). Surprisingly herein we found that marine prokaryotic genomes most commonly contained the three-step pathway. These prokaryotes are predicted to complete the pathway using the *apr*-like *cysH*, which was previously described to behave like an APR reductase in soil bacteria when the gene contains distinct cysteine motifs (Williams et al. 2002; Berndt et al. 2004). In contrast, *Synechococcus* and *Prochlorococcus* genomes encoded the four-step pathway using the PAPS reductase of the true *cysH,* which supports a horizontal gene transfer hypothesis of this bacterial enzyme that was present prior to the Great Oxidation Event (Prioretti et al. 2014; Kopriva et al. 2008; Payette 2025). As observed in plants that use the canonical *APR* for the three-step ASR pathway, many of the prokaryotes that encoded the *apr*-like *cysH* also had copies of the APS kinase, encoded by *cysC*, which phosphorylates APS to PAPS (Fig 1A). While the three-step pathway bypasses PAPS, this sulfodonor is still an important sulfonate donor for synthesizing some DOS metabolites (e.g. cysteate), which can be performed by *cysC* (Kopriva et al. 2008; Tevatia et al. 2015).

As reported previously, all enzymes required for ASR were absent in a majority of genomes queried in the alphaproteobacterial family *Pelagibacteraceae* and the gammaproteobacterial clade SAR86 (Tripp et al. 2008, Dupont et al. 2012). A minor number of *Pelagibacteraceae* and SAR86 contain an ASR-related KO (Fig. 2). Previous work reported *aprAB*, the APS reductase in dissimilatory sulfate reduction, in *Pelagibacteraceae*, where it is hypothesized to act as a mechanism for sulfite detoxification (Smith et al. 2016; De Corte et al. 2021; Tucker et al. 2025), although the bidirectionality of this APS reductase still requires further investigation (Neukirchen et al. 2023; Skyring and Donnelly 1982). We only queried the APS reductase *apr* (K05907) and the *apr*-like *cysH* (K00390) and thus would not have detected *aprAB*, but the dominant trend across *Pelagibacteraceae* and SAR86 was the absence of all ASR KOs. In contrast to previous work, we found no difference in ASR gene content between Marine Group IIa (MGIIa) and Marine Group IIb (MGIIb) Archaea (Orellana et al. 2019). In environmental MAGs from the North Sea, ASR genes were absent in all MGIIa genomes, while MGIIb genomes contained an ATP sulfurylase (*cysD* or *cysN*) and an APS kinase (*cysC*). Here we found no differentiation across this larger sample of the two groups, and instead MGIIa (80%, n = 245) and MGIIb (78%, n =419) were most commonly capable of conducting only the third step of ASR via *cysJ*, which converts sulfite to sulfide. Future work is needed to determine if the MGII are truly sulfur auxotrophs or if ASR annotations need to be improved for the group.

We also identified six new groups of putative marine sulfur auxotrophs. All KOs for ASR are missing from a majority of the taxa in the low %GC *Actinobacteriota*, *Marinisomatota*, *Puniceispirillaceae* (SAR116 clade), *Patescibacteria*, *SAR324*, and *Firmicutes* groups. To our knowledge, none of these marine groups have been reported to be sulfur auxotrophs in the ocean, although the freshwater counterparts of the low %GC *Actinobacteriota* have been previously reported as sulfur auxotrophs (Neuenschwander et al. 2018). *Marinisomatota* (or Marinimicrobia, formerly Marine Group A or SAR406) and *Puniceispirillaceae* represent diverse clades with varying potentials for sulfur utilization reported previously (Thrash et al. 2017; Huang and Wang 2020; Roda-Garcia et al. 2021). The small number of *Patescibacteria* representatives in our queried genomes are assumed to be obligate parasites or symbionts (Lemos et al. 2019), which could lead to gene loss and therefore sulfur auxotrophy (Sakharkar et al. 2004; Nozaki et al. 2005). Finally, very little information exists describing *Firmicutes* in the ocean, as they are more commonly found in soils and host-associated environments (Sul et al. 2013). In our dataset, *Firmicutes* were represented mainly by reference genomes, so the absence of ASR genes in this group is unlikely to reflect genome incompleteness. It is not possible to confirm sulfur auxotrophy without directly assaying these organisms, but almost all lack cultured representatives. Like *Pelagibacteraceae* and SAR86, many of these taxa have streamlined genomes and inhabit oligotrophic environments, which represent conditions where sulfur auxotrophy could provide an evolutionary and ecological advantage (Giovannoni et al. 2014).

### A lower sulfur protein demand is likely a by-product of genome streamlining

The proteome sulfur content of marine microbes exhibited a parabola shape as a function of %GC content, which was expected based on the sulfur amino acid content predicted by codon frequencies (Fig. 3B). However, the magnitudes of the sulfur amino acid contents deviated from the null expectation and are similar to those observed previously (Baudouin-Cornu et al. 2001, Bragg et al. 2006). Random codon usage would predict that methionine, which has a single codon, should occur about half as often as cysteine, which has two codons (∼1/64 vs ∼2/64). Instead, the actual amino acid contents deviated from this null model. Methionine frequencies were observed to be greater than cysteine, indicating that other drivers exist for the sulfur content of predicted proteomes. Previous studies also report similar magnitudes of methionine (∼2.25 - 2.7%) and cysteine (∼1 - 1.75%) frequencies in prokaryotes (Bogatyreva et al. 2006; Lehmann et al. 2016; Vecchio-Pagan et al. 2017). Lower occurrences of cysteine frequencies are potentially the result of a later evolution of cysteine or the cost required to use this amino acid in oxic conditions (Baumann and Oro 1993; Zhou and Imlay 2020). An exception to the trend of methionine and cysteine frequencies was in the marine *Cyanobacteria* (Fig. S4), where cysteine contributed a markedly larger share of proteome sulfur (>35%). Previous reports have also highlighted the exceptionally high cysteine content of cyanobacterial ATP sulfurylase sequences (Prioretti et al. 2014). Here we find that this higher cysteine content is possibly a global proteome feature of *Cyanobacteria*.

Most interestingly, the mean sulfur contents of sulfur auxotrophs’ predicted proteomes (3.3%) were significantly lower than sulfate assimilators (3.6%). We hypothesize that the lower protein sulfur demands of sulfur auxotrophs result from either 1) environmental pressures that exert a selection for lower sulfur demand of the proteome, which represents the cell’s highest cellular sulfur reservoir, or 2) global genome streamlining results in a lower %GC content and therefore an inherently lower sulfur amino acid content (Fig 3B). Generally, amino acid content is thought to be a function of the evolution of the amino acid (Wong 1975), the cost of utilization and maintenance (Heizer et al. 2006), and environmental pressures (Grzymski and Dussaq 2012). Previous work has shown differential macronutrient content of enzymes responsible for responding to the corresponding nutrient, which allows for rapid response to pulses of the limiting nutrient. For example, ASR enzymes in *Escheria coli* have a lower sulfur amino acid content relative to all other enzymes (Baudouin-Cornu et al. 2001). However, it is hard to disentangle the impact of environmental stressors from an organism’s lifestyle strategy (i.e. copiotroph or oligotroph) on the resulting amino acid contents of the global genome. Previous work was able to tease apart these mechanisms with respect to nitrogen by comparing marine and freshwater prokaryotic oligotrophs and found a small bias in both the nucleotide and amino acid profiles of marine strains towards lower nitrogen requirements (Luo et al. 2015). Here, the parabola shape of sulfur content predicts there will be two low sulfur protein demand groups, but almost all of the putative sulfur auxotrophs had streamlined, low %GC genomes, leaving no high %GC sulfur auxotrophs for comparison.

No matter the mechanism responsible for the lower sulfur protein demands, this strategy likely benefits sulfur auxotrophs in times when external sources of organic sulfur are limited which could possibly create a positive feedback that reinforces the sulfur auxotrophy. It is also interesting to consider the strategy of sulfur auxotrophy in the context of the typically limiting macronutrient nitrogen. The SAR11 and SAR86 sulfur auxotrophs uptake ammonia from the environment and also have mechanisms to fortify their nitrogen sources when ammonia may be limiting (Kellom et al. 2022). Ammonia in the environment is present at limiting concentrations, but is already reduced and thus an efficient source for meeting nitrogen demands. In contrast, inorganic sulfate is non-limiting and always available, but must be reduced prior to assimilation. The loss of the sulfate assimilation pathway, as opposed to ammonia uptake, suggests that the energy required for reduction might have a stronger selection pressure than the availability of a reactant in the local environment.

### DOS metabolisms of the marine microbiome determine different fates of organic sulfur

DOS metabolites can be assimilated without reduction only if they contain a reduced sulfur functional group like those of cysteine, methionine, and DMSP (Fig. 1B). Sulfur auxotrophs require these reduced DOS metabolites to grow (Moran and Durham 2019), but reduced DOS metabolites are used by both sulfur auxotrophs and sulfate assimilators and can fulfill up to 100% of the entire bacterial community’s sulfur demand (Kiene et al. 1999). In contrast, degradation of DOS metabolites with oxidized sulfur groups like taurine, isethionate, or DHPS (Fig. 1B) releases toxic sulfite, which is typically assumed to be excreted or detoxified (Moran and Durham 2019). Sulfate assimilators have the enzymatic machinery to reduce and assimilate this sulfite, but direct observation of this mechanism remains to be seen (Uria-Nickelsen et al. 1994; Chen et al. 2021; Baltar et al. 2023).

Because sulfur auxotrophs depend on reduced DOS metabolites, we hypothesized that pathways for degrading these metabolites would be indicative of auxotrophy. However, the potential to degrade reduced DOS metabolites was largely undifferentiated between sulfur auxotrophs and sulfate assimilators (Fig 4A); the only exception being glutathione disulfide degradation, which was indicative of sulfate assimilators rather than sulfur auxotrophs. This undifferentiated overlap of reduced DOS metabolisms suggests that the two groups are in competition for the uptake of these DOS metabolites. While sulfur auxotrophs must always use reduced DOS, the trade-off decision made by sulfate assimilators of when to use ASR or when to assimilate reduced DOS remains to be determined. Future work should consider the metabolisms shared by sulfur auxotrophs and sulfate assimilators to evaluate the extent to which DOS metabolite availability limits or induces competition within marine microbial communities.

The only pathway indicative of sulfur auxotrophy was sulfolactate degradation, of which the reactant is an oxidized DOS metabolite (Fig. 1). Sulfolactate degradation, a common final step in sulfonate degradation, produces pyruvate and releases the sulfonate group as sulfite. Because sulfur auxotrophs cannot reduce sulfite, sulfolactate is likely a carbon source for these organisms. Consistent with this, a SAR11 isolate grew more efficiently on the sulfolactate-precursor, DHPS, as its sole carbon source than on pyruvate (Durham et al. 2019) and SAR11 transcripts of the sulfolactate sulfolyase *suyAB* genes were upregulated during a bloom of diatoms, which typically produce large quantities of DHPS (Sidhu et al. 2024, Durham et al. 2019). Sulfolactate degradation via *suyAB* was largely restricted to *Pelagibacteraceae* (representing 87% of the auxotroph genomes encoding the pathway), consistent with the importance of DHPS to SAR11 growth. *suyAB* was previously identified in a streamlined *Roseobacter* lineage (Zhang et al. 2016) and we also found it in the auxotrophic SAR324 clade. Whether *suyAB* is a trait of *Pelagibacteraceae* or genome streamlining remains to be determined.

The fate of the sulfite released from oxidized DOS remains to be determined. Sulfite export (surveyed as K07090) was highly abundant in the dataset and also undifferentiated between sulfur auxotrophs and sulfate assimilators. However, the annotation of K07090 is based on sequence similarity to genes encoding putative sulfite exporters, such as *tauE* and *safE*, rather than on experimental evidence; to our knowledge, no K07090 protein has been shown to export sulfite (Gristwood et al. 2011). Alternatively, sulfite could be oxidized to sulfate and exported by *suyZ* (Rein et al. 2005), but sulfite oxidation to sulfate was the least prevalent pathway in our survey (Fig. 4). Thus, determining the fate of the sulfite from oxidized DOS will require further functional validation of *yfcA*, *tauE*, and *safE* homologs and identification of *cuyZ* homologs.

### MTA phosphorylase is a common enzyme, but methionine salvage enzymes are missing

The metabolite 5’-methylthioadenosine (MTA) has been commonly reported in marine dissolved organic matter (DOM) (Fiore et al. 2015; Liu et al. 2022; Sacks et al. 2022; Johnson et al. 2023; Bayer et al. 2024) suggesting it is an important component of marine microbial communities’ exudates. MTA is of particular interest because the reduced sulfur functional group of MTA can be recycled to methionine through the methionine salvage pathway (MSP), and it is also an important intermediary produced by many S-adenosyl-L-methionine (SAM)-dependent syntheses, including those for spermidine and acyl homoserine lactone (Parveen and Cornell 2011) (Fig. S10). The intracellular concentrations of MTA, as well as those of the related metabolite S-adenosyl-L-homocysteine (SAH), which is also produced by SAM-dependent reactions, can induce inhibitory metabolic feedbacks and require strict regulation. MTA is shuttled into the MSP by either the two-step pathway using *mtnN* and *mtnK* or the one-step pathway using *mtnP*. SAH concentrations are regulated by the multi-substrate enzyme *mtnN* or by the more specific SAH hydrolase (*ahcY*) (Choi-Rhee and Cronan 2005; Schroeder et al. 1973). Alternatively, microbes may simply excrete the by-products (Schroeder et al. 1973, Johnson et al. 2016). Previous work suggests that bacteria typically utilize *mtnN*, while multi-cellular organisms typically utilize *mtnP* (Hughes 2006; Stępkowski et al. 2005). In contrast, we find that *mtnP* was most common in the surveyed marine prokaryotes, and a majority of genomes surveyed also contained the required *ahcY* for SAH degradation. In particular, almost all of the streamlined *Pelagibacteraceae* genomes contained both the MTA phosphorylase and SAH hydrolase. Interestingly, *Pelagibacteraceae* strains capable of synthesizing spermidine specifically utilize the MTA-producing pathway, as opposed to the alternative spermidine synthesis pathway used by another Alphaproteobacterium, *Ruegeria pomeroyi,* which does not produce MTA (Johnson et al. 2016; Noell et al. 2021). Thus, SAR11 may require the dedicated enzyme of *mtnP* for regulating any potential inhibitory build-up of MTA. The use of two independent enzymes with greater substrate specificity suggests that regulation of the MTA and SAH intermediaries is essential in the marine environment.

*In situ* observations of dissolved MTA in marine DOM are the result of microbial sources (i.e. excretion) and sinks (i.e. uptake) (Kujawinski 2011, Moran et al. 2022). Although a large number of marine microbes contained *mtnP,* which phosphorylates MTA to MTRP, almost all surveyed genomes lacked the enzymes for MSP to complete the recovery of this metabolite as methionine. To our knowledge, MTRP has not been investigated in marine DOM so it remains to be determined if this metabolite is also excreted into marine DOM. It is also possible that under phosphorus-limitation, marine microbes do not employ the MTA phosphorylase and instead excrete MTA into the environment (Johnson et al. 2023). Very little is known about the potential MTA transporter which has been putatively identified as an energy-coupling factor transporter system in the operon for MTA salvage, although it seems to be rare as it was only found in four anaerobic extremophile genomes (Rodionov et al. 2009). Future work to quantify the downstream metabolites of MTA would help to decipher why so many marine microbes, including the sulfur auxotrophs of the SAR11 clade, contain an MTA-degradation strategy without the potential for MSP, resulting in an apparent loss of cellular sulfur.

## CONCLUSION

The importance of DOS metabolites in the global ocean has been explored for decades, starting with DMSP because of its potential climatic impacts (Charlson et al. 1987), and expanding to a greater diversity of DOS metabolites with different sulfur functional groups more recently (Moran and Durham 2019). Here, we found that streamlined genomes of key marine microbial taxa identified as putative sulfur auxotrophs also have significantly lower protein sulfur contents. While the lower protein sulfur demand could provide an advantage for sulfur auxotrophs in conditions when DOS metabolites are limiting, they also have less flexibility in sulfur choice. In contrast, sulfate assimilators have a higher sulfur protein content but have the option to use ASR to assimilate abundant sulfate ions or to assimilate the more limited DOS metabolites.

Ultimately, the availability of and competition for DOS metabolites depends on the tightly coupled but poorly constrained flux between microbial sources and sinks (Moran et al. 2022). While it remains to be determined under what environmental conditions DOS metabolites may be potentially limiting, this study suggests that the dynamics of sulfur as a macronutrient in the global ocean are much more complex than currently recognized.

## ACKNOWLEDGMENTS

We greatly appreciate work by many others to develop and share the publicly available code and data utilized in this study. We also thank Elizabeth Kujawinski, Naomi Levine, and Mary Ann Moran for helpful discussion. This project was funded by the Woods Hole Oceanographic Institution Postdoctoral Scholar program and the Simons Postdoctoral Fellowship in Marine Microbial Ecology.

## DATA AVAILABILITY STATEMENT

All code used for querying publicly available genomes is available on GitHub at https://github.com/emcparland/sulfurtraits. All results tables of Kofamscan searches and predicted proteome calculations, aligned FASTA files for phylogenetic tree making, phylogenetic trees, and custom HMM profiles are available on Zenodo at the DOI 10.5281/zenodo.25202519.

